# pepDockQ: Heterogeneous graph learning for scoring protein–peptide complex structures

**DOI:** 10.64898/2026.12.21.775760

**Authors:** Ying Xia, Daniele Granata, Paolo Marcatili, Jesper Ferkinghoff-Borg, Kresten Lindorff-Larsen

## Abstract

Machine-learning models can generate structural representations of protein–peptide complexes at scale, but their confidence scores may favour incorrect binding modes, highlighting the need for structure-based quality assessment. Here, we present pepDockQ, a heterogeneous graph-learning framework that uses structural and sequence features to score and rank predicted protein–peptide complexes. On a benchmark stratified by receptor sequence identity, pepDockQ ranked first on eight of ten metrics for the most dissimilar targets (0–40% receptor sequence identity). pepDockQ shows improved Pearson correlation with DockQ from 0.67 to 0.74 and Top-1 selection success from 51% to 61% over the strongest baseline. The advantage of the model is greatest in the most difficult setting, recognising high-quality complexes (DockQ ≥ 0.80), where it reaches an AUROC of 0.91 compared to 0.81 for the next-best method. By providing an estimate of interface quality, pepDockQ can rank co-folding outputs and help guide structure-based peptide design.

## Introduction

Protein–peptide interactions control many cellular processes, including signalling, immune recognition, enzyme regulation and cell–cell communication [1–3]. Short-linear motifs also mediate a substantial fraction of protein–protein interactions in the human interactome, often acting as compact functional elements at larger biomolecular interfaces [4–6]. Their modularity, target selectivity and ability to engage broad or shallow binding surfaces have made peptides an increasingly important therapeutic modality [7, 8]. Accordingly, peptide-based drugs now occupy a growing part of the pharmaceutical landscape, with approved agents such as the GLP-1 analogue semaglutide and an expanding clinical pipeline [9, 10].

Structures of protein–peptide complexes are needed to understand binding mechanisms and to guide rational peptide design. Experimental approaches, including X-ray crystallography, cryo-electron microscopy and nuclear magnetic resonance spectroscopy, have provided important structural insight. However, their cost and limited throughput have driven the development of computational alternatives [11, 12]. Docking methods such as HADDOCK [13], FlexPepDock [14] and HPEPDOCK [15] sample peptide poses on receptor surfaces and rank them with physics-based scoring functions. These methods are efficient, but they often approximate receptor flexibility and can be unreliable for highly flexible or intrinsically disordered peptide segments. [16]. AI-based structure prediction has changed this landscape. AlphaFold2 [17], originally developed for monomer structure prediction, was adapted for peptide–protein docking by linking receptor and peptide sequences, initially with a poly-glycine linker [18] or shifting residue numbers [19]. AlphaFold2-Multimer [20] subsequently extended AlphaFold2 to protein complexes, and AlphaFold3 [21] broadened this framework to proteins, peptides, nucleic acids and small molecules. Other models, including Boltz-1 [22], Boltz-2 [23], Chai-1 [24], ColabFold [25] and RoseTTAFold All-Atom [26], have made high-throughput complex generation widely accessible. Yet independent benchmarks show that these models can display structural memorisation and reduced generalisation to new proteins, peptides or binding sites [27–29]. Similarity to training structures can bias predictions towards familiar interface geometries, and incorrect peptide poses may still receive high model confidence. These limitations create a need for independent, structure-based scoring methods that can evaluate the quality of AI-generated protein–peptide complex structures.

Existing quality and interface-scoring approaches only partly address this need. Physics-based scoring functions, including those in Rosetta [30], FoldX [31] and AutoDock Vina [32], estimate binding energies from empirical terms for van der Waals interactions, electrostatics, solvation and hydrogen bonding. Another class of methods uses machine learning to assess complex quality by learning structural patterns. DeepRank [33] uses three-dimensional convolutional networks to represent protein interfaces, whereas InterPepScore [34] uses graph-based features for protein–peptide poses. More recently, GraphPep [35] models residue–residue contacts with an interaction-derived graph neural network and ESM-2 embeddings [36]. A single method that integrates structural and evolutionary signals, represents the heterogeneous peptide–receptor interface explicitly, and returns a model-independent quality estimate for AI-generated protein–peptide complexes is therefore still lacking.

Here we present pepDockQ, a heterogeneous graph-learning framework for scoring AI-generated protein–peptide complex structures. pepDockQ has three main design features. First, it represents each complex as a heterogeneous residue-level graph in which protein and peptide residues are distinct node types connected by intra-protein, intra-peptide and cross-chain edges. This formulation allows relation-specific message passing at an asymmetric interface between a flexible peptide ligand and a structured receptor surface. Second, pepDockQ introduces a structure-based ESM-IF1 embedding derived from the ESM-IF1 inverse folding model [37] by analogy to calculations of mutational free energies for complex formation [38] The calculation captures how the formation of the protein–peptide complex changes residue-level sequence preferences relative to unbound structural contexts, providing an inverse-folding-derived signal of local interface compatibility. Third, pepDockQ is trained with a multi-task objective that combines global DockQ regression, pairwise ranking supervision and edge-level interfacial distance-error prediction. Together, these components enable pepDockQ to learn both global model quality and local interface accuracy for predicted protein–peptide complexes.

We benchmarked pepDockQ against ten established scoring functions on a test set stratified by receptor sequence identity to the training set, and chosen among structures determined after the baseline models were trained. In the most difficult low-sequence-identity test set, pepDockQ ranked first across correlation, model selection and quality classification, with its largest margin for the recognition of high-quality complexes.

## Results

### Overview of the pepDockQ framework

Figure 1 summarises the pepDockQ workflow. For each predicted protein–peptide complex, pepDockQ builds a heterogeneous residue-level graph with separate node types for peptide and protein residues. Edges are defined by a 10 Å minimum interatomic distance cutoff [39] and are assigned to three relation classes: intra-peptide, intra-protein and cross-chain protein–peptide contacts. Node features combine ESM-2 embeddings, Z-scale physicochemical descriptors [40], calculations based on ESM-IF1 embeddings and backbone dihedral angles. Specifically, we use ESM-IF1 embeddings to capture binding-associated shifts in residue-level sequence preferences between complexed and unbound states. Edge features encode local geometry through Gaussian radial basis expansions of distances between backbone atoms (N, C*α*, C and O) and side-chain centers of mass (SC-COMs) [41].

**Fig. 1.**
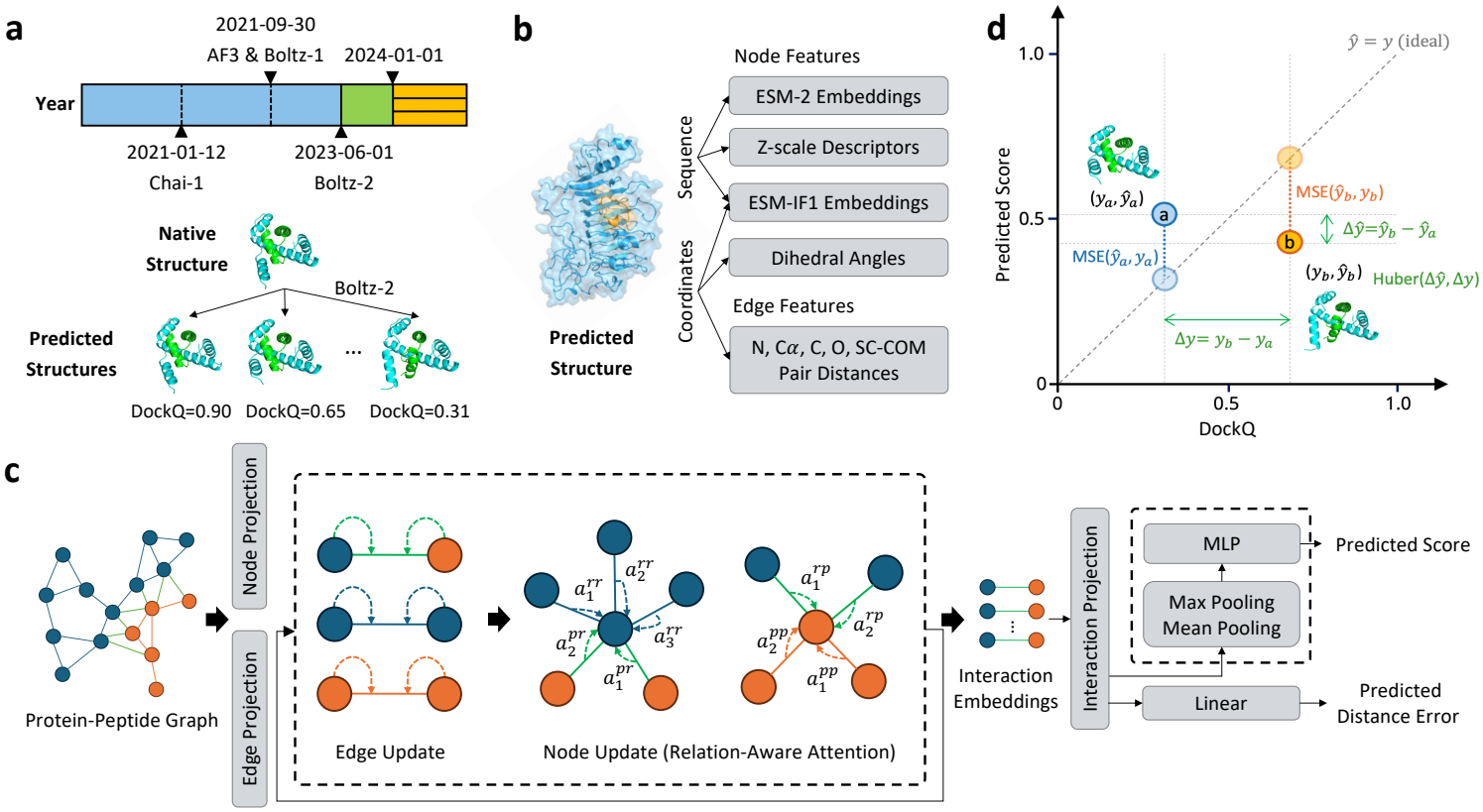
Overview of the protein–peptide complex quality assessment framework. **(a)** Time- and sequence-based dataset split. PDB complexes were first partitioned using the most recent training-data cutoff among the evaluated generative models (Boltz-2, 1 June 2023). Complexes deposited before this date were used for training, complexes deposited up to 1 January 2024 for validation, and later complexes for testing. The test set was further separated by maximum sequence identity to training proteins (low-sequence-identity: 0–40%, medium-sequence-identity: 40–80% and high-sequence-identity: 80–100%). Then, Boltz-2 was used to generate diverse structures for each complex. **(b)** Feature extraction. Node features include ESM-2 embeddings, Z-scale descriptors, the ESM-IF1 embeddings and backbone dihedral angles. Edge features encode pairwise distances between backbone atoms (N, C*α*, C and O) and the side-chain mass centre. **(c)** Network architecture. Protein and peptide nodes are refined through relation-aware edge updates and attention-based node updates with interaction-type-specific coefficients (*a*^*rr*^, *a*^*rp*^, *a*^*pr*^ and *a*^*pp*^). Cross-chain interaction embeddings are passed to a linear head for per-edge distance error and to an MLP head over pooled embeddings for the global score. **(d)** Training loss. The loss combines per-structure mean squared error against DockQ, a pairwise Huber term on Δ*ŷ* −Δ*y* for pairs of predicted structures from the same native complex and a soft-target cross-entropy loss for edge-level distance errors (see Methods).

The graph is then processed by a heterogeneous graph neural network (HGNN). In contrast to homogeneous scoring models, the HGNN keeps separate message-passing channels for intra-peptide, intra-protein and cross-chain edges. Each layer first updates edge representations using incident node features and then updates node representations with relation-aware attention. The attention module uses interaction-type-specific key, query and value projections, with separate coefficients for protein–protein (*a*^*rr*^), protein–peptide (*a*^*rp*^), peptide–protein (*a*^*pr*^) and peptide–peptide (*a*^*pp*^) interactions.

After *L* HGNN layers, the two directional cross-chain edge representations for protein-peptide edges and peptide-protein edges are symmetrised by averaging, concatenated with their endpoint node features, and passed through a non-linear layer to obtain cross-chain interaction embeddings, which are then fed into two prediction heads. The global scoring head applies mean and max pooling and maps the resulting graph-level representation to a continuous DockQ-like quality score. The edge-level head predicts interfacial distance errors for cross-chain residue pairs. During training, an auxiliary pairwise objective also matches predicted score differences to observed DockQ differences for pairs of predicted structures from the same native complex; this objective explicitly trains the model to rank predicted complex structures correctly.

We benchmarked pepDockQ against ten established scoring functions on the test set: five confidence-based predictors (LIS[42], ipSAE[43], ipTM[20], pDockQ[44], pDockQ2[45] and five structure-based scoring functions (HADDOCK3[46], ITScore-PP[47], Rosetta[30], InterPepScore[34], GraphPep[35]). Performance was assessed against the ground-truth DockQ [48] along three complementary axes that together characterise a scoring function’s practical utility: (i) *correlation* with model quality, (ii) *ranking and selection* of the best model (Top-*k* success rate), and (iii) *classification* of model quality at the standard DockQ thresholds of 0.23 (acceptable), 0.49 (medium) and 0.80 (high) [48]. For structure-based scores where lower values indicate better models, the sign was inverted so that “higher is better” held uniformly and all metrics were directly comparable.

Existing comparisons of protein–peptide scoring functions do not always control for sequence similarity between the test and training sets. When test-set receptors closely resemble training examples, high performance may reflect memorisation of known interfaces rather than genuine generalisation, making it difficult to judge how a method will perform on novel targets. To address this, we stratified the test set by the maximum receptor sequence identity to any training-set protein into three groups: 0–40%, 40–80% and 80–100%, corresponding to low-, medium- and high-sequence-identity test sets, respectively, and focused our primary analysis on the low-sequence-identity test set (0–40%), which provides the strictest test of generalisation. This stratification also revealed how each method’s performance degraded as sequence similarity to the training set decreased.

In this low-sequence-identity test set, pepDockQ ranked first on eight of the ten metrics (Table 1), trailing only pDockQ2 at the acceptable threshold (DockQ ≥0.23) in both AUROC and AUPRC. The margins were largest in the most stringent scenario of selecting and recognising high-quality (DockQ ≥0.80) complexes. Additional analyses showed that pepDockQ also performed strongly in the medium- and high-sequence-identity test sets, ranking first on six and nine of the ten metrics, respectively (Tables S1 and S2).

**Table 1.** Performance of pepDockQ and baseline scoring functions on the low-sequence-identity test set. Bold and underlined values indicate the best and second-best performance in each column, respectively.

|  | Correlation | Top-1 success rate (%) |  |  | Classification (AUROC) |  |  | Classification (AUPRC) |  |  |
| Method | Pearson | ≥0.23 | ≥0.49 | ≥0.80 | ≥0.23 | ≥0.49 | ≥0.80 | ≥0.23 | ≥0.49 | ≥0.80 |
|---|---|---|---|---|---|---|---|---|---|---|
| HADDOCK3 | 0.021 | 58.2 | 31.6 | 3.8 | 0.443 | 0.520 | 0.573 | 0.482 | 0.252 | 0.034 |
| ITScore-PP | 0.208 | 51.9 | 22.8 | 6.3 | 0.662 | 0.604 | 0.613 | 0.636 | 0.278 | 0.055 |
| GraphPep | 0.241 | 53.2 | 29.1 | 5.1 | 0.624 | 0.632 | 0.717 | 0.619 | 0.322 | 0.105 |
| Rosetta | 0.241 | 64.6 | 43.0 | 8.9 | 0.622 | 0.671 | 0.713 | 0.630 | 0.383 | 0.126 |
| InterPepScore | 0.382 | 49.4 | 27.8 | 1.3 | 0.682 | 0.714 | 0.446 | 0.715 | 0.492 | 0.023 |
| ipSAE | 0.560 | 77.2 | 44.3 | 7.6 | 0.837 | 0.755 | 0.661 | 0.812 | 0.461 | 0.051 |
| ipTM | 0.592 | 79.7 | 43.0 | 11.4 | 0.850 | 0.763 | 0.649 | 0.832 | 0.454 | 0.043 |
| LIS | 0.599 | 78.5 | 43.0 | 10.1 | 0.847 | 0.742 | 0.623 | 0.806 | 0.416 | 0.030 |
| pDockQ | 0.627 | 75.9 | 48.1 | 10.1 | 0.857 | 0.832 | 0.812 | 0.833 | 0.565 | 0.189 |
| pDockQ2 | 0.667 | 79.7 | 50.6 | 11.4 | **0.878** | 0.842 | 0.724 | **0.874** | 0.636 | 0.084 |
| **pepDockQ** | **0.738** | **84.8** | **60.8** | **12.7** | 0.871 | **0.874** | **0.905** | 0.866 | **0.686** | **0.317** |

### Correlation between predicted scores and DockQ

pepDockQ tracks ground-truth DockQ more closely than every baseline across the three sequence-identity test sets (Fig. 2). It achieves the highest Pearson correlation (*r*) in every test set, with *r* = 0.738, 0.827 and 0.836 in the three test sets, respectively. The confidence-based predictors forms a second tier. pDockQ2 is the strongest of them, reaching *r* = 0.667, 0.773 and 0.741, while pDockQ, ipTM, LIS and ipSAE range from 0.560 to 0.627 in the low-sequence-identity test set. pDockQ2 also declines from *r* = 0.773 in the medium-sequence-identity test set to 0.741 in the high-sequence-identity test set, whereas pepDockQ improved across the three test sets. The structure-based scoring functions agree far less with DockQ. The strongest of them, InterPepScore, reaches only *r* = 0.382, 0.349 and 0.457, and HADDOCK3 was near zero in the low-sequence-identity test set (*r* = 0.021; Table 1). We note here that not all of these baseline models were developed for these tasks of distinguishing correct from incorrect poses, nor to correlate with DockQ scores, and so lower correlations of these methods is not unexpected.

**Fig. 2.**
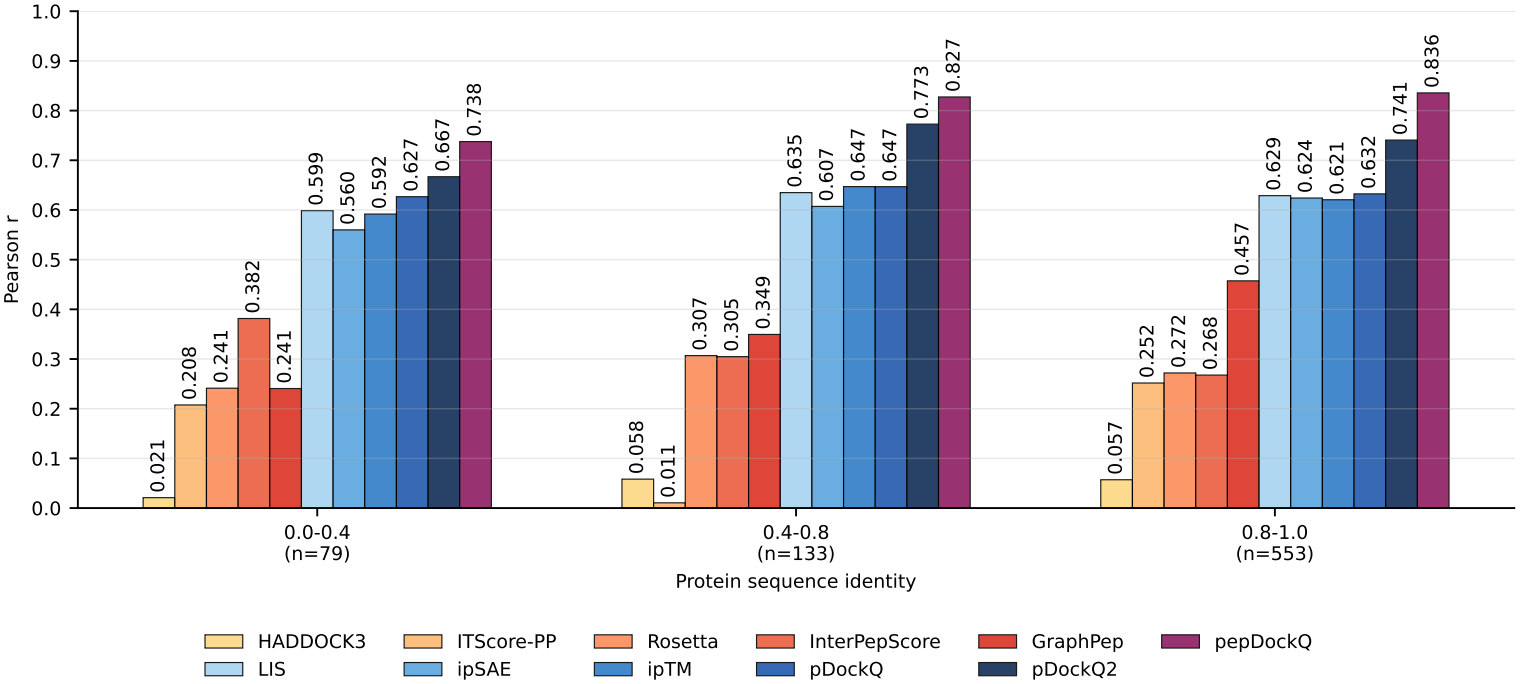
Agreement between scoring functions and ground-truth DockQ. Pearson *r* between each scoring function and DockQ, computed within three sequence-identity test sets. All ten baselines and pepDockQ are shown.

The scatter plots for the low-sequence-identity test set resolve these differences at the level of individual structures (Fig. 3). pepDockQ predictions cluster tightly along the diagonal across the full quality range. The confidence-based scores systematically overestimate quality in the low-to-mid DockQ range, where many low-quality structures receive high scores. Finally, the structure-based scoring functions display a wide dispersion. HADDOCK3 and ITScore-PP produce near-random scatter, while Rosetta shows a weak positive trend with a large variance.

**Fig. 3.**
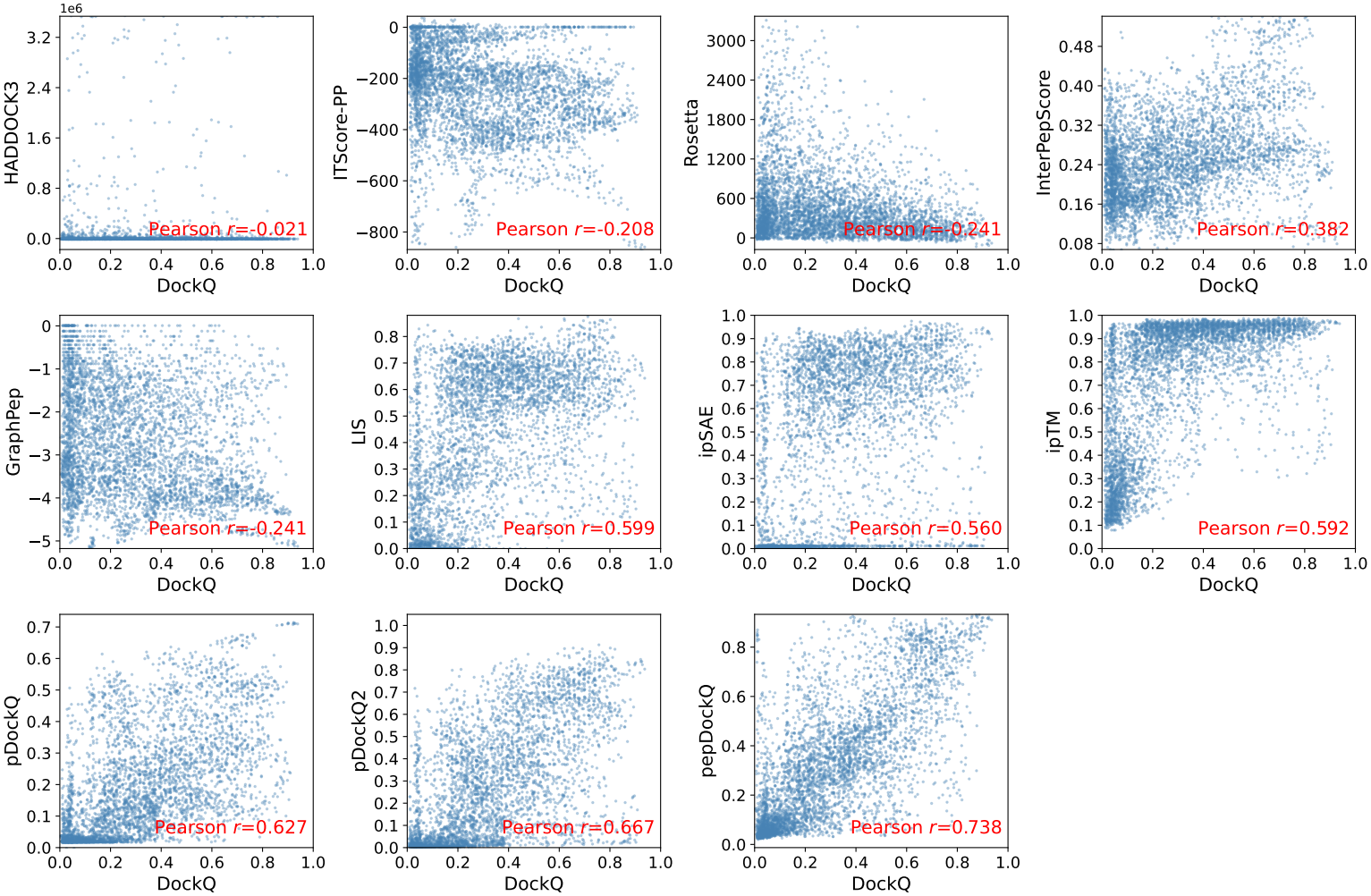
Score–DockQ scatter plots in the low-sequence-identity test set. Each panel shows the relationship between a scoring function and ground-truth DockQ for the low-sequence-identity test set. Pearson *r* is annotated in each panel.

### Ranking performance across scoring functions

pepDockQ also selects higher-quality models than the baselines at the target level, again in the low-sequence-identity test set (Fig. 4). For each method, we calculated the fraction of targets for which at least one top-*K* prediction reaches DockQ ≥0.49, as a function of *K*, and found pepDockQ gives the highest success rate at every value of *K* (Fig. 4a). From approximately 61% at Top-1, pepDockQ approaches the upper bound possible with our samples (∼83%) by Top-50. The confidence-based predictors form a second group, with pDockQ2 at ∼51% and ipTM at ∼43% at Top-1. The structure-based scoring functions trail further behind, with Rosetta at ∼32%, ITScore-PP at ∼23% and HADDOCK3 at ∼22% at Top-1. Most methods converge towards the upper bound once *K* exceeded 20, so the difference between the various methods are most pronounced at small *K*.

**Fig. 4.**
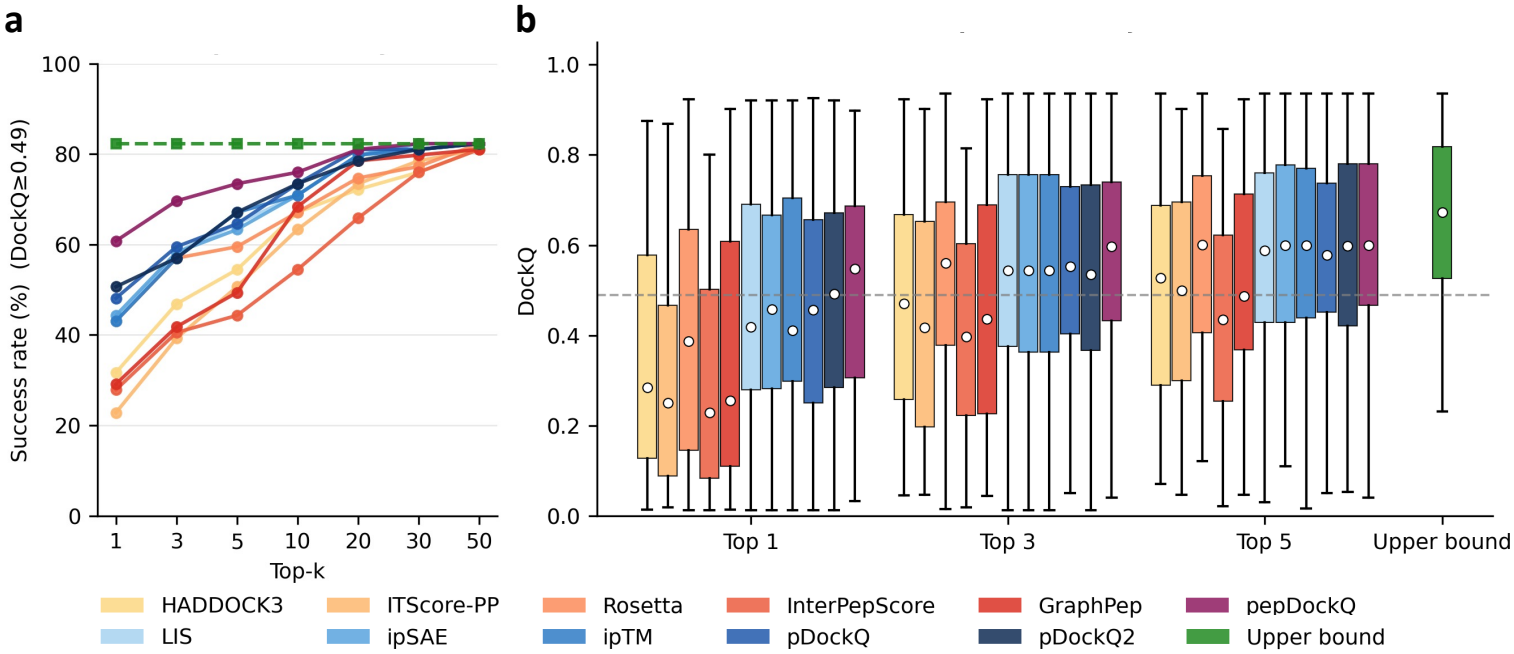
Ranking performance in the low-sequence-identity test set. Results for the low-sequence-identity test set. **(a)** Success rate (fraction of targets with at least one top-*K* prediction achieving DockQ ≥ 0.49) as a function of *K*. The dashed green line indicates the sampling upper bound. **(b)** Distribution of the best DockQ among the top-*K* selected structures for each target. The dashed grey line marks DockQ = 0.49. White circles indicate means.

We also calculated the per-target distribution of the best DockQ among the top-*K* selected structures (Fig. 4b). At Top-1, pepDockQ gives the highest median DockQ and the narrowest interquartile range, so its top-ranked selections are both higher in quality and more consistent. The advantage decreases at Top-3 and Top-5, where every method gains from the additional candidates, but pepDockQ keeps the highest median throughout. The Top-1 success rates in Table 1 show the same ordering. pepDockQ reaches 84.8%, 60.8% and 12.7% at the ≥ 0.23, ≥ 0.49 and ≥ 0.80 thresholds, compared with 79.7%, 50.6% and 11.4% for the next-best method, pDockQ2.

### Classification of model quality

pepDockQ classifies model quality more accurately than the other models at the medium and high thresholds, again focusing on the low-sequence-identity test set (Table 1, Fig. 5). At the lenient acceptable threshold (DockQ ≥0.23), pDockQ2 gives the highest AUROC (0.878) and AUPRC (0.874), narrowly ahead of pepDockQ (0.871 and 0.866). At the medium threshold (DockQ ≥ 0.49), pepDockQ surpasses all baselines in both AUROC (0.874 against 0.842 for pDockQ2) and AUPRC (0.686 against 0.636). This margin is largest at the stringent high-quality threshold (DockQ ≥ 0.80), where pepDockQ reaches AUROC 0.905 and AUPRC 0.317, against 0.812 and 0.189 for the next-best method, pDockQ. The quality classification from structure-based scoring functions is lower at every threshold. Their AUROC values range from 0.443 to 0.717, and their AUPRC values fall below 0.13 at the high-quality threshold.

**Fig. 5.**
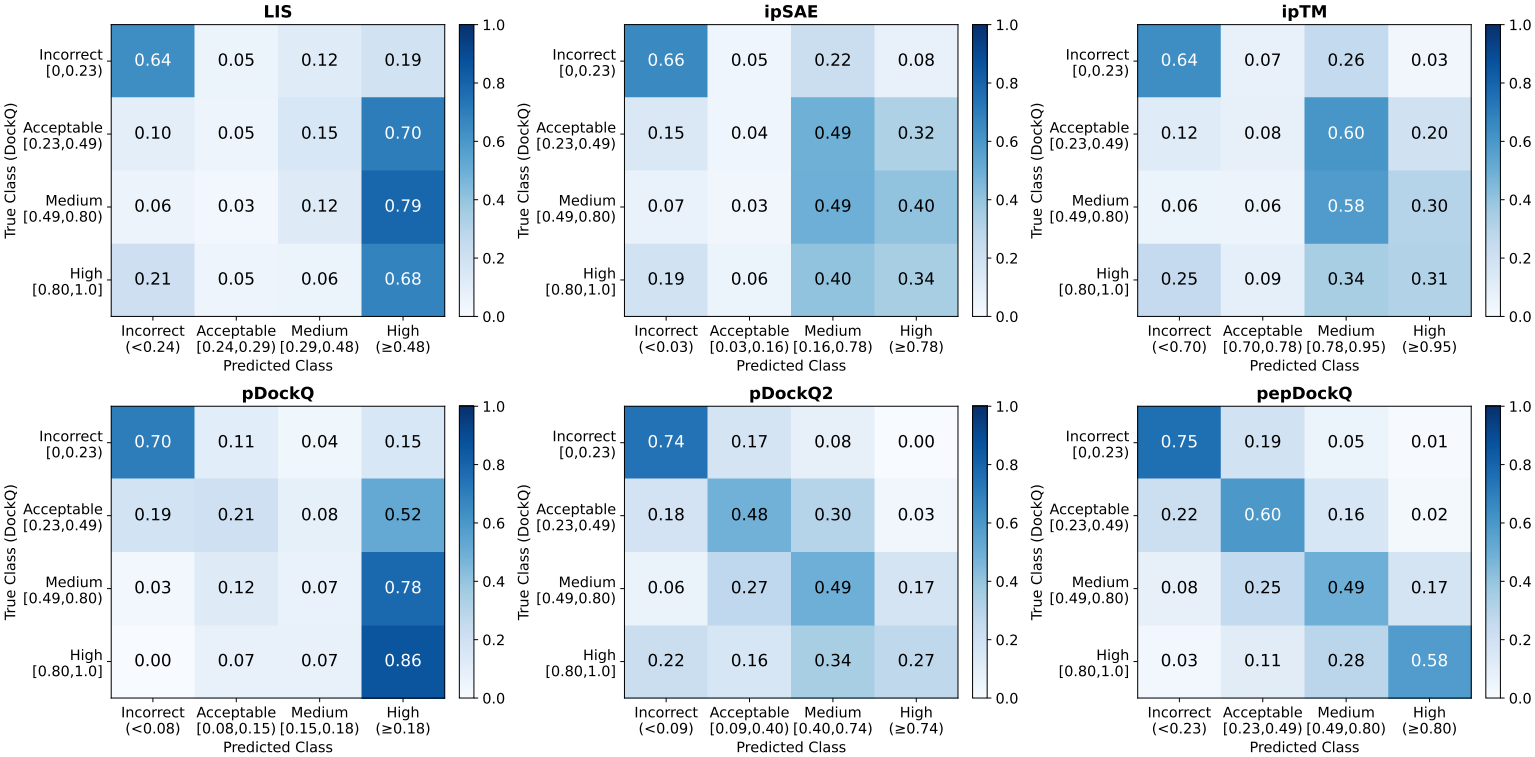
DockQ-class assignment in the low-sequence-identity test set. Row-normalised confusion matrices for four DockQ classes: incorrect (*<* 0.23), acceptable (0.23–0.49), medium (0.49–0.80) and high quality ( ≥ 0.80), computed for the low-sequence-identity test set. pepDockQ used the same DockQ thresholds for prediction; other methods used validation-set thresholds that maximised MCC. Diagonal enrichment indicates better class assignment.

We can inspect these differences in greater detail based on the row-normalised confusion matrices (Fig. 5), focusing again on the low-sequence-identity test set. pepDockQ clearly produces the most diagonal matrix. It correctly assigns 73% of incorrect structures and 79% of high-quality structures, and stayed reasonably accurate on the medium-sequence-identity test set. LIS, ipSAE and ipTM instead show a systematic upward bias, placing 59–76% of acceptable and medium-quality structures in the high-quality class. pDockQ and pDockQ2 has a weaker high-quality bias than LIS and ipTM, but remains less balanced than pepDockQ. In summary, pepDockQ separates the four quality levels more evenly than the baselines, rather than defaulting to high-quality calls.

### Case studies of binding model selection

In order to see how the methods ranked competing protein–peptide binding models, we selected two low-sequence-identity test cases for illustration (Fig. 6). For 9CDU (0% sequence identity to the training set), ipSAE, ipTM and pDockQ2 all selected the same low-quality binding model (DockQ = 0.291) and scored it highly (ipSAE = 0.832, ipTM = 0.966, pDockQ2 = 0.540). LIS and pDockQ selected a marginally better alternative (DockQ = 0.302), and the structure-based scoring functions also missed the correct binding site. In contrast, pepDockQ selected a near-native model (DockQ = 0.796; pepDockQ = 0.738), even though the other methods scored that model low (pDockQ = 0.176, pDockQ2 = 0.399).

**Fig. 6.**
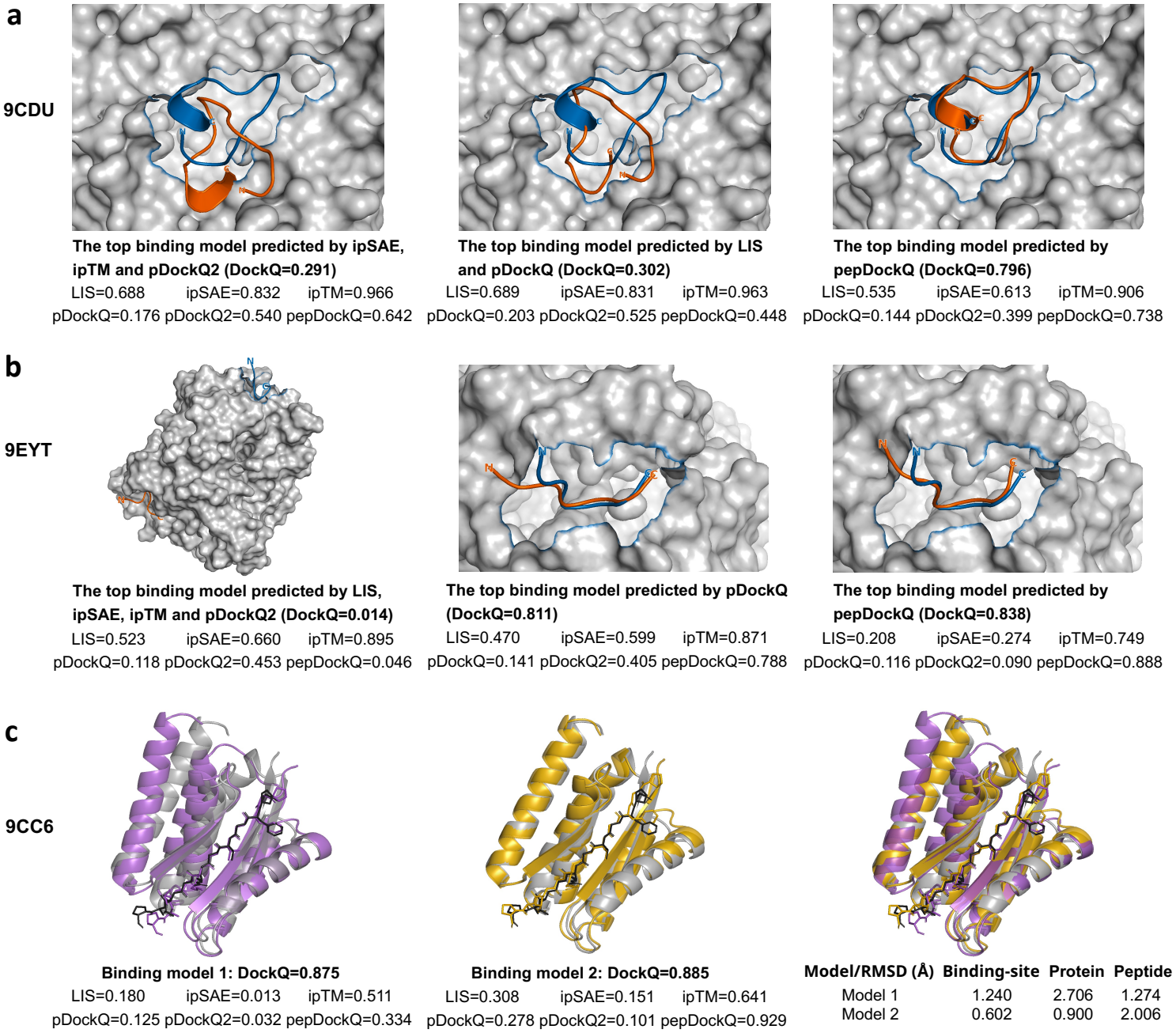
Case studies of binding model selection. In **(a)** and **(b)**, receptor surfaces are shown in grey, reference peptides in blue and selected predicted peptides in orange. Scores from all ML-based methods are annotated below each panel. **(a)** For 9CDU, most scoring functions selected low-accuracy poses (DockQ = 0.291–0.302), whereas pepDockQ selected a near-native model (DockQ = 0.796; pepDockQ = 0.738). **(b)** For 9EYT, LIS, ipSAE, ipTM and pDockQ2 selected an incorrect model (DockQ = 0.014), whereas pDockQ and pepDockQ selected high-quality poses (DockQ = 0.811 and 0.838, respectively). **(c)** Comparison of two predicted poses for 9CC6 with similar DockQ scores but markedly different pepDockQ scores. Model 1 (purple) and model 2 (yellow) are superimposed on the experimental structure (grey protein and black peptide). Proteins are shown as cartoons and peptides as sticks. DockQ and the six scoring-function values are reported below each pose, and RMSDs relative to the experimental structure are summarised on the right. Model 2 has lower binding-site and protein RMSDs but a higher peptide RMSD, and receives a higher pepDockQ score.

The second case, 9EYT (40% sequence identity to the training set), showed a related failure. LIS, ipSAE, ipTM and pDockQ2 all ranked an incorrect binding model first (DockQ = 0.014) and scored it highly (for example, ipTM = 0.895, pDockQ2 = 0.453). pDockQ recovered a high-quality model (DockQ = 0.811), and pepDockQ selected the most accurate candidate (DockQ = 0.838; pepDockQ = 0.888). In both cases, the confidence-based and structure-based scoring functions favoured globally plausible but locally incorrect peptide placements, whereas pepDockQ selected the model that most closely matched the native interface.

For the third case, 9CC6 (0% sequence identity to the training set), two poses achieved high DockQ scores (0.875 and 0.885), yet pepDockQ strongly favoured model 2 over model 1 (0.929 versus 0.334). Relative to the experimental structure, model 2 exhibited lower binding-site RMSD (0.602 versus 1.240 Å) and protein RMSD (0.900 versus 2.706 Å), despite a higher peptide RMSD (2.006 versus 1.274 Å). This comparison suggests that, in this case, pepDockQ favoured more accurate receptor and binding-site geometry over lower peptide RMSD alone.

### Ablation studies

To quantify the contribution of each aspect of the model, we ablated pepDockQ along three axes and re-evaluated every variant on the low-sequence-identity test set, the scenario where generalisation matters most (Table 2). For the *feature* ablations, we removed one node-feature group at a time: the ESM-IF1 embeddings, ESM-2 embeddings, Z-scale descriptors and backbone dihedral angles. For the *architecture* ablations, we replaced the heterogeneous graph with a homogeneous graph that merges the peptide and protein node types and collapses the four edge relations into one, and removed the relation-aware attention in favour of standard graph attention with shared projections. For the *loss* ablations, we removed the pairwise ranking term and the auxiliary edge-level distance-error head in turn. All variants shared the training data, schedule and hyperparameters of the full model. We report the same four metrics across the three evaluation axes used in the main comparison: Pearson *r* with DockQ, Top-1 success rate at DockQ ≥ 0.49, and AUROC and AUPRC at the medium-quality threshold DockQ ≥ 0.49. The full model reached *r* = 0.738, a Top-1 success rate of 60.8%, AUROC 0.874 and AUPRC 0.686.

**Table 2.** Ablation study on the low-sequence-identity test set. Each row removes a single component from the full pepDockQ model. Metrics are Pearson correlation (*r*) with DockQ, Top-1 success rate (%) at DockQ ≥ 0.49, and AUROC and AUPRC at DockQ ≥ 0.49. Higher is better for all columns.

| Variant | Pearson *r* | Top-1 (%)<br>(≥0.49) | AUROC<br>(≥0.49) | AUPRC<br>(≥0.49) |
|---|---|---|---|---|
| Full pepDockQ | 0.738 | 60.8 | 0.874 | 0.686 |
| *Feature ablations* |  |  |  |  |
| − ESM-IF1 embedding | 0.621 | 50.6 | 0.804 | 0.584 |
| − ESM-2 embedding | 0.635 | 58.2 | 0.820 | 0.603 |
| − Z-scale | 0.726 | 54.4 | 0.874 | 0.660 |
| − backbone dihedral | 0.702 | 50.6 | 0.857 | 0.674 |
| *Architecture ablations* |  |  |  |  |
| homogeneous graph | 0.687 | 53.1 | 0.838 | 0.624 |
| − relation-aware attention | 0.685 | 48.1 | 0.850 | 0.604 |
| *Loss ablations* |  |  |  |  |
| − pairwise ranking term | 0.726 | 51.9 | 0.871 | 0.675 |
| − edge-level distance head | 0.707 | 55.7 | 0.852 | 0.652 |

Almost every ablation reduced performance across the four metrics (Table 2). Removing the ESM-IF1 embedding caused the largest drop among the feature ablations, lowering Pearson *r* to 0.621 ( −0.117), Top-1 success to 50.6% ( −10.2 points), AUROC to 0.804 ( −0.070) and AUPRC to 0.584 ( −0.102). This indicates that the inverse-folding-derived binding signal contributes substantially beyond the sequence and geometric features. Removing the ESM-2 embeddings had the next-largest effect on correlation, lowering Pearson *r* to 0.635 ( −0.103). Removing the Z-scale descriptors had the smallest effect, leaving correlation and AUROC essentially unchanged (Pearson *r* = 0.726, AUROC = 0.874), so the inverse-folding model and language-model features jointly carry most of the predictive signal.

The two architecture ablations degraded correlation by a similar margin (Δ*r* ≈ − 0.05). Removing the relation-aware attention caused the largest single Top-1 drop in the study, to 48.1% ( −12.7 points), and lowered AUPRC to 0.604 ( −0.082). Collapsing the heterogeneous graph into a homogeneous one gave a comparable AUROC of 0.838 ( −0.036) and a Top-1 of 53.1% ( −7.7 points). These results indicate that relation-specific message passing at the asymmetric protein–peptide interface is essential, particularly for ranking.

Within the loss ablations, removing the pairwise ranking term, as expected, mainly affected ranking, lowering Top-1 success to 51.9% ( −8.9 points) while leaving correlation almost unchanged (*r* = 0.726). Removing the edge-level distance head had a smaller, more uniform effect, with the largest drop in AUPRC, which fell to 0.652 (−0.034).

## Discussion

We have introduced pepDockQ, a heterogeneous graph-learning framework for scoring the quality of AI-generated protein–peptide complex structures. Across correlation, ranking and classification, pepDockQ ranks first on eight of the ten metrics in the low-sequence-identity test set and retains its advantage as receptor similarity to the training set increases. It also performs well in selecting and identifying high-quality complexes (DockQ ≥ 0.80) supporting its potential use in prioritising candidates for downstream analyses and design.

Three findings emerge from the comparison. First, the confidence-based predictors derived from co-folding models (LIS, ipSAE, ipTM, pDockQ and pDockQ2) form a consistent second tier but systematically overestimate quality in the low-to-mid DockQ range and show an upward class bias, placing many acceptable and medium-quality structures in the high-quality class. This behaviour is expected for scores that report a model’s internal confidence rather than an independent measurement of interface accuracy, and this is precisely the failure model in the two selected case-studies of 9CDU and 9EYT, where globally plausible but locally incorrect peptide placements receive high confidence. Second, the structure-based scoring functions developed for model ranking (HADDOCK3, ITScore-PP, Rosetta, InterPepScore and GraphPep) agree far less with DockQ, consistent with earlier observations that physics- and knowledge-based terms transfer less well to the flexible, shallow interfaces characteristic of peptide binding [16, 49]. Third, controlling for receptor sequence identity turned out to be essential: several methods that appear competitive on unstratified test sets degrade sharply on low-sequence-identity targets, so evaluations that do not control for similarity to the training set can overstate performance on novel targets.

The ablation experiments attribute pepDockQ’s performance to specific design choices. ESM-IF1 embeddings were the single most informative component, and removing it produced the largest feature-level drop across all four metrics. This supports the interpretation that contrasting inverse-folding likelihoods between bound and unbound contexts isolates an interface-localised signal that is not captured by sequence embeddings or backbone geometry alone. The relation-aware attention and the heterogeneous graph formulation were most important for ranking, indicating that direction- and relation-specific message passing at the asymmetric peptide–receptor interface is what enables fine discrimination between competing binding modes. The pairwise ranking term contributed to model selection with little effect on absolute correlation, as intended.

Several limitations remain. The ESM-IF1 embedding is an inverse-folding-derived proxy rather than a direct thermodynamic quantity [38], and it inherits any biases of ESM-IF1; pairing it with physics-based estimates or molecular-dynamics refinement [50] may sharpen the energetic interpretation. The current benchmark focuses on Boltz-2-generated complexes, with quality assessed using DockQ. Further evaluation on structures from AlphaFold3, Chai-1 and other docking pipelines would help establish pepDockQ’s broader applicability. Finally, the current model scores static poses, whereas peptide binding is often conformationally heterogeneous.

Beyond quality assessment, a fast and model-independent interface score has a direct role in design. Because pepDockQ produces a per-complex quality estimate and an edge-level interfacial distance-error prediction, it can rank co-folding outputs during inference and provide a guidance signal for structure-based peptide and biologics design, where accurate interface modelling underpins the growing pipeline of peptide therapeutics [51]. The same formulation extends naturally to other asymmetric interfaces, including antigen–antibody complexes, where distinguishing near-native from decoy interfaces is central to affinity-driven design.

## Methods

### Graph construction

pepDockQ represents each protein–peptide complex as a heterogeneous graph *G* = ( *V, E*). The node set *V* = *V*_*p*_ ∪ *V*_*r*_ contains one node per residue, where *p* denotes the peptide and *r* denotes the receptor protein. This distinction allows the network to learn different representations for a short, flexible peptide and a comparatively rigid receptor surface. The edge set is partitioned into four relation types, *E* = *E*_*pp*_ ∪ *E*_*rr*_ ∪ *E*_*pr*_ ∪ *E*_*rp*_, corresponding to intra-peptide, intra-protein, peptide→protein and protein→peptide directional contacts, respectively. The two cross-chain sets *E*_*pr*_ and *E*_*rp*_ represent opposite directions of the same peptide–protein residue pairs, allowing direction-specific message passing before symmetrisation at the readout stage. An edge is placed between residues *i* and *j* when their minimum inter-atomic distance is below 10 Å. This cutoff includes direct contacts and nearby second-shell residues while limiting graph density.

#### Node features

Each residue node is described by a multi-modal feature vector that fuses sequence-level and structure-level information. On the sequence side, we extract per-residue embeddings from the ESM-2 protein language model [36], which distils evolutionary and functional constraints learned across billions of protein sequences, and append Z-scale physicochemical descriptors [52], a compact set of principal-component-derived variables encoding hydrophobicity, steric bulk, and electronic character. On the structure side, backbone dihedral angles *ϕ, ψ*, and *ω* are represented as their sine–cosine pairs {sin *ϕ*, cos *ϕ*, sin *ψ*, cos *ψ*, sin *ω*, cos *ω*} to preserve periodicity, providing the model with a direct readout of local backbone geometry.

We also introduce the ESM-IF1 embedding, a residue-level feature that uses inverse folding models as structure-conditioned probes of binding-associated change. ESM-IF1 predicts amino-acid identities from backbone coordinates [37]. Its per-residue log-likelihoods have been used as zero-shot proxies for mutational fitness [53] and as structural embeddings for protein stability prediction [54]. We extend this idea by comparing inverse-folding likelihoods between bound and unbound structural contexts in the same way as thermodynamic stability calculations can be used estimate mutational effects on complex formation [55]. The resulting shift thus reports how formation of the protein–peptide complex changes the sequence preferences compatible with each local backbone environment.

Concretely, ESM-IF1 assigns to each residue of a fixed backbone a conditional distribution over the 20 amino acids. For every position *i* and each non-wild-type substitution, we compute the log-likelihood ratio relative to the wild-type identity, which under the free-energy interpretation of inverse folding approximates the negative change in folding free energy, −*β*ΔΔ*G*_fold_ [38]. We evaluate ESM-IF1 in three structural contexts, namely the bound complex 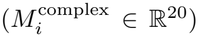, the isolated receptor 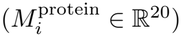 and the isolated peptide 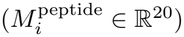, and define the per-residue ESM-IF1 embedding entries as

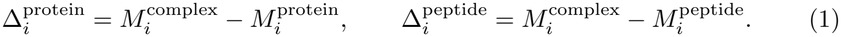

Invoking the thermodynamic cycle 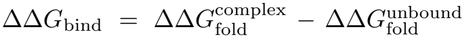, this subtraction cancels the intrinsic folding contribution and the model’s marginal sequence-frequency term, isolating the context-dependent, interface-specific effect of each point mutation ( ≈ −*β*ΔΔ*G*_bind_). The resulting (*L*_prot_ + *L*_pep_) × 20 predicted ESM-IF1 embeddings takes large magnitudes at interfacial positions and near-zero values elsewhere, providing a physically motivated proxy for binding-induced reorganisation of the local effective energy landscape at the protein–peptide interface. Positive entries indicate that complex formation makes particular amino-acid chemistries more compatible with the local structural environment, consistent with favourable packing and intermolecular contacts, whereas negative entries point to reduced compatibility, local strain, or weaker interface complementarity.

#### Edge features

For a pair of adjacent residues *i* and *j*, we compute pairwise distances among five representative atoms from each residue: four backbone atoms (N, C*α*, C, O) and the side-chain centers of mass (SC-COMs). This yields a 5 × 5 distance matrix that jointly captures backbone–backbone, backbone–side-chain, and side-chain–side-chain geometry. Each of the 25 distances is expanded into a set of Gaussian radial basis functions,

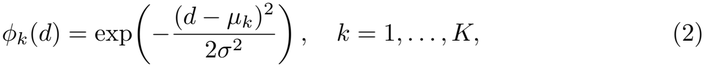

where {*µ*_*k*_} are evenly spaced centres and *σ* controls the kernel width. The concatenation of all radial-basis-function-expanded distances forms the final edge feature vector.

### Model architecture

Raw node and edge features are first embedded into a shared *d*-dimensional latent space. For node projection, each input feature is independently mapped by a non-linear projection, and the resulting vectors are concatenated to form the initial node representation 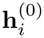. Edge features are projected by an MLP to yield the initial edge representation 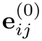 for the edge between nodes *i* and *j*. These representations are then refined by a stack of *L* heterogeneous graph neural network (HGNN) layers. We distinguish four edge types *τ* ∈ {pp, rr, pr, rp}, corresponding to intra-peptide, intra-protein, peptide →protein, and protein →peptide directional contacts. Each HGNN layer consists of two sequential stages: an edge update followed by a node update with multi-head relation-aware attention.

#### Edge update

For each edge type *τ*, the edge representation is refined by concatenating its current feature with those of its incident nodes, passing the result through a relation-specific two-layer MLP with GELU activation, and combining it with the previous edge representation through a residual connection followed by layer normalisation:

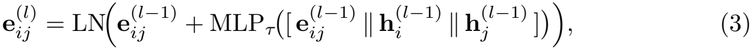

where [· ∥ · ] denotes concatenation and LN denotes layer normalisation. The two cross-chain directions (peptide → protein and protein →peptide) are updated through separate relation-specific MLPs and are symmetrised only at the readout stage.

#### Node update

Node representations are refined via multi-head scaled dot-product attention over each incoming edge type, followed by aggregation across types. We use *H* attention heads with per-head dimension *D* = *d/H*. For a target node *j* of node type *t* receiving messages along edge type *τ*, head-wise key and value projections are computed from the updated edge representation, and a head-wise query projection is computed from the target node:

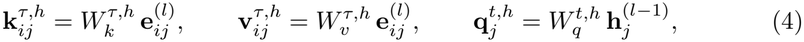

where 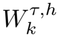, 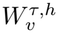 are edge-type-specific projections, 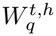 is a node-type-specific query projection, and *h* ∈ {1, …, *H*} indexes the attention head. Attention coefficients are obtained by a softmax over each target node’s incoming neighbours of a given edge type:

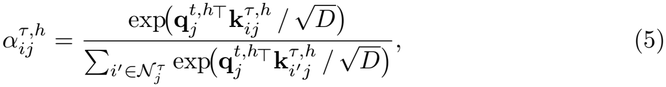

where 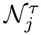 is the set of neighbours of *j* connected by edge type *τ* . The per-type message is the attention-weighted sum of value vectors across heads, concatenated into a single *d*-dimensional vector:

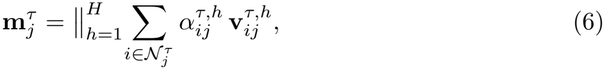

where ∥ denotes concatenation across heads. Messages from different incoming edge types are summed and projected by a node-type-specific output transform 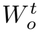. The result is combined with the previous node representation through a learnable gated residual connection and layer normalisation:

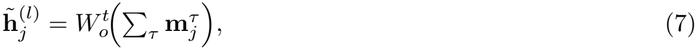

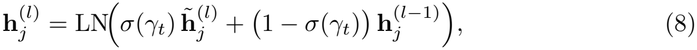

where *γ*_*t*_ ∈ ℝ is a learnable scalar gate per node type and *σ* denotes the sigmoid function.

#### Edge-level readout

After *L* HGNN layers, the two cross-chain directional edge representations 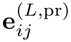 and 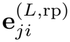are symmetrised by averaging, then concatenated with their endpoint node features and projected through a two-layer MLP to obtain the cross-chain interaction embedding **z**_*ij*_:

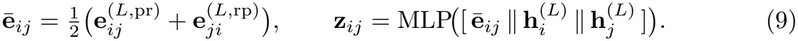

#### Prediction heads

The interaction embeddings {**z**_*ij*_} are passed to two parallel prediction heads.

*Global DockQ head*. Cross-chain edge representations are aggregated into a graph-level vector by parallel mean- and max-pooling, followed by layer normalisation and a two-layer MLP with sigmoid activation, yielding a scalar quality score *ŷ* ∈ [0, 1]:

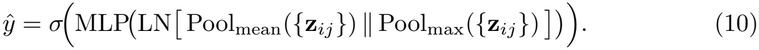

*Interfacial distance-error head*. For each cross-chain edge (*i, j*) ∈ E_pr_, a linear head maps **z**_*ij*_ to logits over *B* uniform bins spanning [*e*_min_, *e*_max_], from which a softmax-normalised predicted distribution 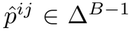 is obtained. The output is interpreted as a distribution over the signed per-edge distance error 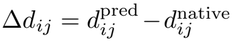 between the predicted and native inter-residue distances.

#### Training objectives

pepDockQ is trained with a multi-task objective combining global DockQ regression and local interfacial distance-error prediction.

The *global DockQ objective* sources two predicted structures *a* and *b* from the same native complex per mini-batch, supervised by an absolute MSE term and a pairwise Huber ranking term:

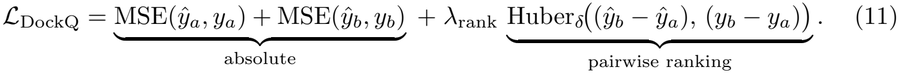

The Huber threshold *δ* provides robustness to outlier DockQ differences while preserving sensitivity near zero, and *λ*_rank_ controls the weight of the ranking term.

The *interfacial distance-error objective* supervises the distance-error head with a Gaussian soft target. For each edge, the target distribution over bin centres 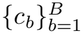 is

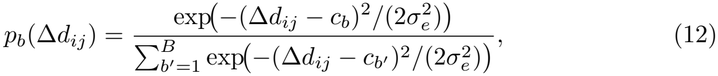

where *σ*_*e*_ is the Gaussian width in units of the bin width. The head is trained with cross-entropy averaged over all cross-chain edges:

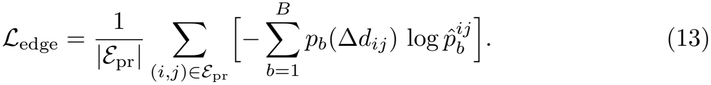

Compared with one-hot or label-smoothed targets, this distributes probability mass according to the metric distance to each bin centre, providing smoother gradients near bin boundaries.

The total training loss combines the two objectives:

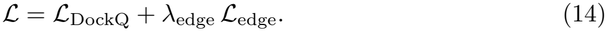

### Dataset

We assembled experimental protein–peptide complexes from the PDB and retained complexes that met three criteria: experimental resolution ≤3.5 Å, peptide length ≤ 50 residues with receptor length ≥ 50 residues, and at least three intermolecular interactions identified by PLIP [56]. The resulting dataset contained 11,782 protein–peptide complexes, comprising 7,457 unique peptides and 7,451 unique receptors.

To reduce leakage from structure-generative model training data, complexes were partitioned by deposition date. We used 1 June 2023, the Boltz-2 training-data cutoff shown in Fig. 1a, as the temporal boundary. Complexes deposited before this date formed the training set. Complexes deposited from 1 June 2023 to 1 January 2024 formed the validation set. Complexes deposited after 1 January 2024 formed the test set.

A deposition-based cutoff is, however, not a sufficient criterion to avoid overlap between training and test data, as newly deposited structures may be homologous (or even identical) to earlier structures used during training. To assess generalisation across different levels of receptor similarity, the test set was further stratified by maximum sequence identity to proteins in the training set. For each test complex, we assigned the receptor protein to one of three subgroups according to its highest sequence identity to any training-set receptor, computed with MMseqs2 [57]: 0–40%, 40–80% or 80–100%, corresponding to low-, medium- and high-sequence-identity test sets, respectively,

For each complex, Boltz-2 predicted structures were generated under three multiple sequence alignment (MSA) settings: no MSA for either chain, MSA for the protein only, and MSA for both the protein and peptide. We generated 32 independent samples per setting, yielding 96 candidate predicted structures per complex. To increase structural diversity and reduce redundancy, candidates were selected by two-dimensional binning over DockQ and ipTM. DockQ measured structural accuracy relative to the experimental reference, whereas ipTM measured the model’s internal confidence in the predicted interface. Within each bin, the candidate with the highest combined DockQ and ipTM score was retained as the representative predicted structure.

For the test set, we retained only PDB entries with at least ten representative predicted structures after this selection procedure. This filter ensured that each test target contained enough predicted structures for ranking-based evaluation.

### Baseline scoring functions

We compared pepDockQ with ten baseline scoring functions. Five are confidence-based predictors derived from AI structure prediction models: LIS and ipSAE summarise local or interface-level confidence from predicted alignment-error information [42, 43]; ipTM is an interface-specific confidence score commonly reported by AlphaFold-derived multimer models [20]; pDockQ and pDockQ2 combine model confidence and interface-contact information to estimate the quality of predicted protein complexes [44, 45]. Five are structure-based scoring functions originally developed for model ranking: HADDOCK3 and ITScore-PP use physical, empirical or knowledge-based interaction terms [46, 47]; Rosetta scores protein–peptide models using an energy function with terms for packing, solvation, electrostatics and hydrogen bonding [30]; InterPepScore evaluates protein–peptide poses using graph-based structural features [34]; and GraphPep is a graph neural network scoring model trained on protein–peptide docking poses with residue-contact representations and protein language model embeddings [35].

### Evaluation criteria

We evaluated each scoring function against ground-truth DockQ using three groups of metrics. First, we measured score–DockQ agreement by Pearson correlation (*r*), computed after pooling predicted structures within each sequence-identity subgroup. For lower-is-better scores, including Rosetta, ITScore-PP, HADDOCK3 and GraphPep, the sign of *r* was reversed so that positive correlations consistently indicated better agreement with DockQ.

Second, we assessed per-target ranking performance. For each PDB target, predicted structures were ranked by each method and the best DockQ among the top *K* predictions was recorded for *K* = 1, 3 and 5. We also reported a method-independent upper bound, defined as the best DockQ among all sampled predicted structures for that target. Top-*K* success rate was calculated as the fraction of PDB targets for which at least one of the top *K* predictions reached a given DockQ threshold, evaluated at DockQ ≥0.23, DockQ ≥ 0.49 and DockQ ≥0.80.

Third, we evaluated classification performance using DockQ thresholds of 0.23, 0.49 and 0.80, which define incorrect, acceptable, medium- and high-quality structures. Because pepDockQ was trained to approximate DockQ directly, pepDockQ predictions were classified using the same three numerical thresholds. For the other scoring functions, method-specific score thresholds were selected on the validation set by maximising the Matthews correlation coefficient (MCC) for each binary DockQ cutoff. These thresholds were then applied to the test set to generate row-normalised four-class confusion matrices. The MCC therefore served only to select operating thresholds on the validation set and was not itself reported as a test-set performance metric. Threshold-independent binary classification performance was summarised by the area under the receiver operating characteristic curve (AUROC) and the area under the precision-recall curve (AUPRC), each computed at the acceptable, medium and high DockQ thresholds (Table 1).

### Computational settings

#### Network configuration

The scoring network used *L* = 4 heterogeneous message-passing layers with a hidden width of *d* = 256 and *H* = 4 attention heads, giving a per-head dimension of *D* = 64. Each input feature was first projected by a dedicated MLP encoder. The per-feature hidden allocations summed to the hidden width: ESM-2 embedding= 128, ESM-IF1 embedding = 88, Z-scale = 8 and backbone dihedrals = 32.

#### Regularisation

To limit overfitting to the high-capacity ESM-2 channel, we applied ESM-specific augmentation. Each residue embedding received dropout of 0.15 and additive Gaussian noise scaled to its local standard deviation (*σ* = 0.1), and the ESM path used a heavier dropout of 0.3. Standard transformer regularisation was applied throughout, with attention, hidden and feature dropout of 0.15 each, and stochastic depth (DropPath) increasing linearly across layers up to 0.1.

#### Loss hyperparameters

For the global DockQ objective, the Huber threshold was *δ* = 0.1 and the ranking weight was *λ*_rank_ = 1.0. For the interfacial distance-error objective, the signed per-edge error was binned into *B* = 32 bins spanning [−5, 30] Å, the Gaussian soft-target width was *σ*_*e*_ = 1.5 bins, and the edge-loss weight was *λ*_edge_ = 0.01.

#### Optimisation and implementation

Models were trained with the Adam optimiser at a learning rate of 5 × 10^−5^ and a batch size of 32 on a single CUDA GPU. Each training step processed a pair of predicted structures drawn from the same complex, with pairs formed by a cyclic shuffling scheme so that every predicted structure contributed to the pairwise ranking supervision. Model selection used the validation split.

## Data availability

Data used for the analyses presented in this work are available on Zenodo at https://zenodo.org/records/22883580.

## Code availability

All custom code and scripts used for the analyses presented in this work are available on GitHub (https://github.com/KULL-Centre/_2026_xia_pepDockQ).

## Acknowledgments

We acknowledge a grant from the Carlsberg Foundation for computing resources (CF21-0392). The was also supported by the PRISM (Protein Interactions and Stability in Medicine and Genomics) centre funded by the Novo Nordisk Foundation (NNF18OC0033950, to K.L.-L.) and a NovoStar PostDoc grant from Novo (“Generative active learning for novel peptide drug design”, ERCB-359). We also acknowledge fruitful scientific discussions with Dr. Daniel Liao Mulnaes.

